# Impact of Host Genetic Background on HIV-1-Induced Vacuolar Myelopathy in Transgenic Mice

**DOI:** 10.64898/2026.12.09.770243

**Authors:** Chunyan Hu, Paul Jolicoeur

**Affiliations:** Laboratory of Molecular Biology, Clinical Research Institute of Montreal, 110 Pine Avenue West, Montréal, Québec, H2W 1R7, Canada; Department of Microbiology and Immunology, Université de Montréal, Montréal, Québec, H3C 3J7, Canada; Division of Experimental Medicine, McGill University, Montréal, Québec, H3G 1A4, Canada

**Author notes:** Correspondence to: Dr Paul JOLICOEUR, MD, Ph.D., Clinical Research Institute of Montreal, 110 Pine Avenue West, Montréal, Québec, H2W 1R7 Canada, (P.J.).

**Keywords:** HIV-1, CNS disease, oligodendrocytes, modifier genes, myelin basic protein promoter

## Abstract

Transgenic (Tg) mice expressing HIV-1 in oligodendrocytes, under the regulation of the myelin basic protein (MBP) gene promoter (MBP/HIV^Wt^), develop vacuolar myelopathy (VM) similar to human HIV-1 associated VM. To determine whether host genes influence its development, we first crossed C3H Tg mice with mice from 17 different strains. Thoracic spinal cord vacuoles were most abundant in F1 crosses involving PL/J, SWR/J, DBA/2, P/J, AKR/J and CD-1 strains and less numerous in those involving CE/J, BALB/c, A/J, C58/J and BUD/BNJ parents. Secondly, Tg mice were crossed for at least 6 generations on outbred CD-1 and on 9 inbred backgrounds (A/J, AKR, BALB/c, CBA/J, C57BL/6, C58/J, FVB/J, SWR/J and 129/J). Qualitative vacuole differences (tiny *vs* large/irregular) were noticed among strains. Also, only mild disease was present in some strains (CBA/J, BALB/c, AKR, C3H/HeN, C57BL/6, C58/J and A/J), whereas VM was severe in 129/J, FVB/NJ, SWR/J and CD-1 Tg strains. An additional cross showed that VM was more severe in (CBA x PL/J)F1 than in parental CBA/J Tg mice, suggesting that CBA/J resistance may be recessive. Together, our data reveal the existence of modifier genes for the development of VM in this model and identify specific mouse strains which should be instrumental for the identification of some of them. The close similarity of this mouse model with HIV-1 associated human VM suggests that some of these modifier genes may control the development of human HIV-1 associated VM.

## INTRODUCTION

Infection with HIV-1 induces a number of pathological lesions in the central nervous system (CNS) which have been classified in at least three groups, based on their aspects and distribution: HIV encephalitis, diffuse HIV leukoencephalopathy and vacuolar myelopathy (VM) (1,2). Clinically, patients with HIV encephalitis and leukoencephalopathy show cognitive impairment, dementia, motor deficits, disorientation (3–6), whereas clinical signs of VM are those associated with spinal cord injury, namely progressive spastic limb paralysis, ataxic gait and autonomic dysfunction such as urinary retention/incontinence and erectile problems (7–9). HIV encephalitis and leukoencephalopathy are characterized respectively by multiple disseminated foci of macrophages/microgial cells or diffuse white matter damage. These pathological lesions often co-exist and affect mainly subcortical structures, and are associated with brain atrophy, neuronal loss, white matter pallor, perivascular lymphocyte cuffing, microglial nodules, multinucleated giant cells and astrocytosis (2, 5, 10–12). In contrast, VM is largely restricted to the spinal cord. It occurs in ∼ 25% of HIV-infected patients and is the most common cause of spinal cord disease in AIDS patients. It is characterized by the development of interlamellar vacuoles in the white matter tracts of the spinal cord (13–15) [for review, see (7, 16)]. The vacuoles are usually topographically restricted to the dorsal and lateral tracts of the thoracic spinal cord and are often associated with the presence of infiltrating macrophages, some typically within vacuoles (2, 14, 17). These lesions are strikingly similar to those arising in some other myelopathies, namely that of Canavan’s disease and that associated with vitamin B12 or folate deficiency.

The molecular and cellular basis of the CNS lesions in HIV encephalopathy have been extensively studied. The large majority of the HIV- or SIV-infected brain cells represent microglial/macrophagic cells, mainly located in the white matter (18–27). Astrocytes are also frequently infected (24, 28, 29). These infected cells are likely to be critical for triggering CNS pathology, possibly through the release of toxic factors affecting bystander neurons and oligodendrocytes both of which have been shown to be only rarely infected. In patients with VM, HIV-1 infected macrophages/microglial cells have also been detected in the affected regions of the spinal cord (14, 17, 30–33), and levels of HIV RNA in spinal cord were found to correlate with extent of vacuolar lesions by some investigators (17, 33), but not others (31, 34–36), suggesting that another HIV-infected cell subset may drive the development of these vacuoles, as pointed out earlier (31). The fact that MBP/HIV Tg mice, which express HIV in oligodendrocytes, develop vacuolar myelopathy (37) is consistent with this interpretation.

Host genetic factors have been shown to modulate the course of HIV infection and/or disease (38–43). For example, the delta32/delta32 mutation of CCR5 largely abolishes infection and several HLA alleles protect against high viral load. Also, some APOL1 alleles significantly enhance the severity of HIV-associated nephropathy (44, 45). Similarly, host genetic factors which either protect against (CCR5^wt/delta32^) or predispose to (CCR5^I/I249^ , MBL2-O/O, HLA A-24 or ApoE4 alleles) HIV- or SIV-associated neurocognitive impairment, neuropathy or CNS disease have been identified (38, 39, 42, 46–56), although some controversies remain (49, 57).

However, less is known on the host genes capable of modulating various forms of VM, including those induced by HIV-1. The knockdown of the Nat8l gene was reported to suppress spongiform leukodystrophy in the Aspa^Nur7/Nur7^ mouse model of Canavan’s disease (58). Also, among the identified SNP modulating vitamin B12 blood concentration (59), some may be relevant to the VM induced by vitamin B12 deficiency. Regarding HIV-associated VM, it is of interest to note that some patients have been described as developing somewhat atypical forms of VM, either concurrently with HIV encephalitis (60, 61) and at a very rapid rate (62), or showing signs of spinal cord injury at initial presentation (60, 63) or lesions affecting predominantly the cervical cord (62) or sparing the posterior column (64). Likely, some of these VM types may be caused by unique HIV-1 variants (42), but it is also possible that some others reflect the presence of host modifier genes.

Because so much remain to be learned on the host-HIV interactions (65), in particular those related to VM, we decided to develop the necessary genetic tools required to understand the cellular and molecular pathways involved in spinal cord vacuole formation following HIV infection. To do so, we used the only available animal model of HIV-induced VM amenable to genetic studies, the MBP/HIV^Wt^ Tg mice (37). These Tg mice express the entire HIV-1 genome (strain NL4-3) in oligodendrocytes, under the regulatory elements of the gene encoding the myelin basic protein (MBP), and progressively develop interlamellar vacuoles restricted to the cervical/thoracic region of the spinal cord. The disease is very similar to the VM observed in HIV-1 infected individuals. We present here our initial work in which MBP/HIV^Wt^ Tg mice were bred on a large number of different mouse backgrounds. We were able to identify mouse strains which enhance or decrease the formation of spinal cord vacuoles or somehow alter their morphology.

## MATERIALS AND METHODS

### Mice

The MBP/HIV^WT^ Tg mice (F4100) have been described previously (37). They have been maintained on the C3H background for >15 generations by breeding as heterozygotes with normal C3H/HeN mice obtained from Harland or Charles River (Canada). The PL/J (# 000680), SWR/J (# 000689), DBA/2J (# 000671), P/J (# 000679), AKR/J (# 000648), LP/J (# 000676), C57L/J (# 000668), FVB/NJ (# 001800), CBA/J (# 000656), 129P3/J (# 00690), BUB/BnJ (# 000653), C58/J (# 000669), A/J (# 000646) and CE/J (# 000657) mice were purchased from the Jackson Laboratory (Bar Harbor, Maine). The BALB/c (# 028), CD-1 (# 022) and C57BL/6N (# 027) mice were purchased from Charles River. Animals were kept in specific pathogen-free (SPF) rooms. Animal studies followed guidelines and regulations set by the Canadian Council on Animal Care and were approved by the institutional Animal Care Committee of the Institut de Recherches Cliniques de Montréal (A-5069).

### Preparation of CNS tissues

Mice were euthanized in a CO2 chamber and then immersion fixed in 4% paraformaldehyde for 7 days with their skulls opened and skin, viscera removed. The spines were decalcified in 0.5 M EDTA for 20 to 30 days, then cervical and upper thoracic spinal cords were dissected to 4 segments to evaluate different levels and embedded in paraffin. Paraffin blocks were sectioned (5 μm) transversely and stained by the conventional hematoxylin and eosin (H&E) staining method.

### Western blot analysis

Protein expression was assessed by Western blot analysis of brain extracts from mice of different Tg lines using rabbit anti-Nef antisera, and anti-actin antibodies (for protein loading), as described previously (66).

### Semi-quantitation analysis

Semi-quantitation analysis of vacuolar lesions was performed by direct examination at low magnification (5X) of 3-4 H&E stained tissue sections by assigning a score of 0 to 4. The average number of vacuoles on each section was counted and a score assigned as followed: 0 (none): no vacuole; 1 (mild): < 10 vacuoles; 2 (moderate) 10-40 vacuoles, 3 (severe): 40-100 vacuoles and 4 (very severe): > 100 vacuoles or clusters of vacuoles. All quantitation was performed by an investigator who was blinded as to the transgene status of the animals. The scores of each animal in each group were added, and a mean obtained.

### Image analysis

Quantification of vacuolar lesions was performed on digital images of H&E-stained sections of spinal cords by using Northern Eclipse 6.0 software (Empix Imaging). The sections were scanned and color images were captured by using Zeiss Axiophot supported with Northern Eclipse. For each spinal cord, one section from the thoracic cord was evaluated. The cord area anterior to the central canal was assessed at 10x magnification (2 images/cord) for vacuolar lesions.

Vacuolar lesions were quantitated in a semiautomated format in the anterior half of the white matter of spinal cord transections (anterior and lateral funiculi to the level of the central canal). Only vacuoles >30 pixels and having a round to oblong shape [a shape factor of >0.4, where shape factor = (4 · π · area)÷(perimeter^2^)] (Northern Eclipse version 6.0 Empix software) were counted. Use of these criteria minimized the inclusion of tissue-processing artifacts (e.g., fine vacuolation caused by solvent extraction of lipids and tissue tears) and of small blood vessels in the analysis. Large blood vessels were manually deleted from the images. Using the thresholding capability of the Northern Eclipse software, the number of vacuoles/mm^2^ and the percent of the total area assessed that was occupied by vacuoles were calculated. All quantitation was performed by an investigator who was blinded as to the transgene status of the animals.

### Statistical analysis

The number of vacuoles per mm^2^, the percentage of the total area occupied by vacuoles from Tg and non-Tg groups were tabulated as means ± standard errors of the means (SEMs). Comparison between Tg and non-Tg groups was performed by using an unpaired two-tailed Student’s *t* test. Comparison between Tg genotype and genetic background was performed using the 2-way ANOVA. For comparison of VM in 129/J (6 months of age) with (C3H X 129/J)F1 (15 months of age) Tg mice, a three-way ANOVA test was used. With both ANOVA tests, for significant terms and interactions, post-hoc pairwise comparisons were performed using Tukey test and p-values adjusted for multiple testings with Holm method. Differences were considered significant if *p* was <0.05. Statistical analysis was done using SPSS 7.5 for Windows (SPSS Inc., Chicago, Illinois, USA).

## RESULTS

### Development of vacuolar myelopathy in F1 MBP/HIV^Wt^ Tg mice

The MBP/HIV^Wt^ (line F4100) Tg mice were first bred for >15 generations on the C3H/HeN background. A group was aged for 14 to 16 months and examined for the development of vacuolar myelopathy. The extent of the lesions in the cervical-thoracic spinal cord was mild/moderate in most (∼66%) animals, although a large proportion (∼33%) still developed severe or very severe lesions **(Figs 1A, B)**. Males C3H MBP/HIV^Wt^ Tg mice were then crossed with female mice from 17 different strains (S) to generate (C3H X S) F1 MBP/HIV^Wt^ Tg mice. These F1 Tg and non-Tg mice were allowed to age and were sacrificed at 14 to 16 months of age. Their thoracic and cervical spinal cord were processed for histology and the number, morphology and size of their vacuoles were assessed blindly, using a scale from mild to very severe.

**Fig. 1:**
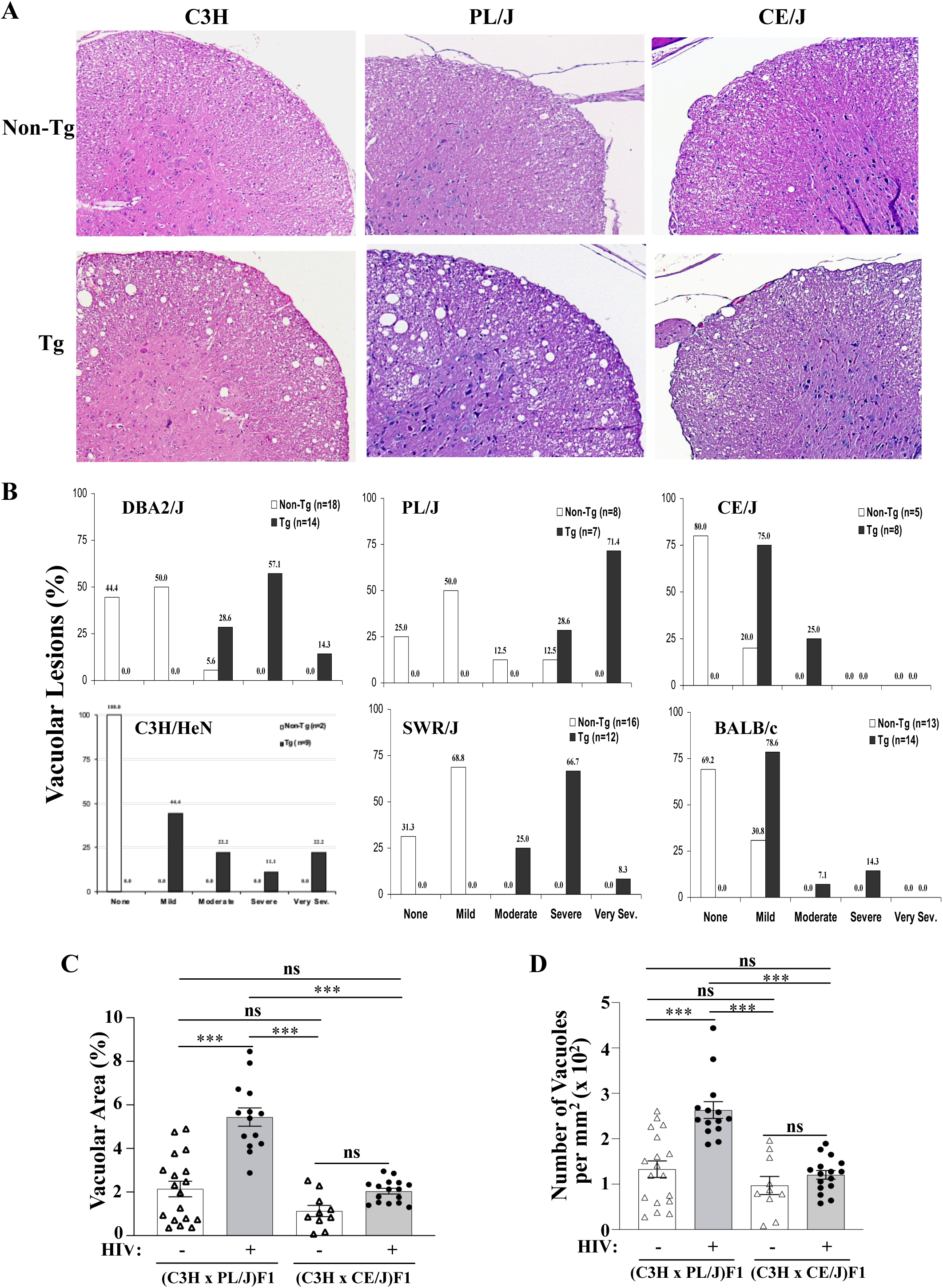
Histopathology of spinal cords from F1 MBP/HIV^Wt^ Tg mice. MBP/HIV^Wt^ Tg mice bred for >15 generations on the C3H/HeN background were crossed with normal mice from different strains to generate F1 Tg mice. These F1 Tg mice and their non-Tg littermates were sacrificed after 14-16 months and their thoracic spinal cord assessed for pathological lesions. **(A)** Light microscopy sections of spinal cord of MBP/HIV^Wt^ Tg mice and their non-Tg controls crossed with C3H, PL/J or CE/J mice and showing moderate, very severe and mild lesions, respectively. **(B)** The histograms show the semi-quantitative assessment of vacuolar lesions in a selected number of F1 Tg mice and their control littermates. Vacuolar lesions were quantitated, using a relative score of 0 (no vacuoles) to 4 (very severe), as described in Materials and Methods. The percentage of animals in each category is shown. **(C, D)** Quantitation of vacuolar lesions in F1 Tg mice presenting the most severe [(C3H X PL/J)F1] and less severe [(C3H X CE/J)F1] vacuolar lesions. Quantitation was performed using the Northern Eclipse program, as described in Materials and Methods, scoring for vacuolar area (**C**) and for number of vacuoles (**D**). Statistical analysis between Tg genotype and genetic background was performed using the 2-way ANOVA using Tukey test for post-hoc pairwise comparison (p-value adjusted for multiple testing with Holm correction). *** p <0.001; ns, not significant.

In the control non-Tg F1 mice, mild vacuolation was observed relatively rarely in most strains, but was more frequent in F1 non-Tg mice derived from the PL/J, SWR/J, DBA/2, P/J and AKR parents **(Fig 1B**, **Fig 2)**, suggesting that these strains are spontaneously more prone to age-related vacuole formation. Comparative statistical analysis of PL/J, SWR/J and DBA/J non-Tg mice with other non-Tg strains (PL/J *versus* 129/J, A/J, BUB/BnJ, C57L/J, CBA/J, CD-1) (SWR/J or DBA/J *versus* 129/J, A/J, BUB/BnJ) showed significant differences in vacuolation (**Table S1**).

**Fig. 2:**
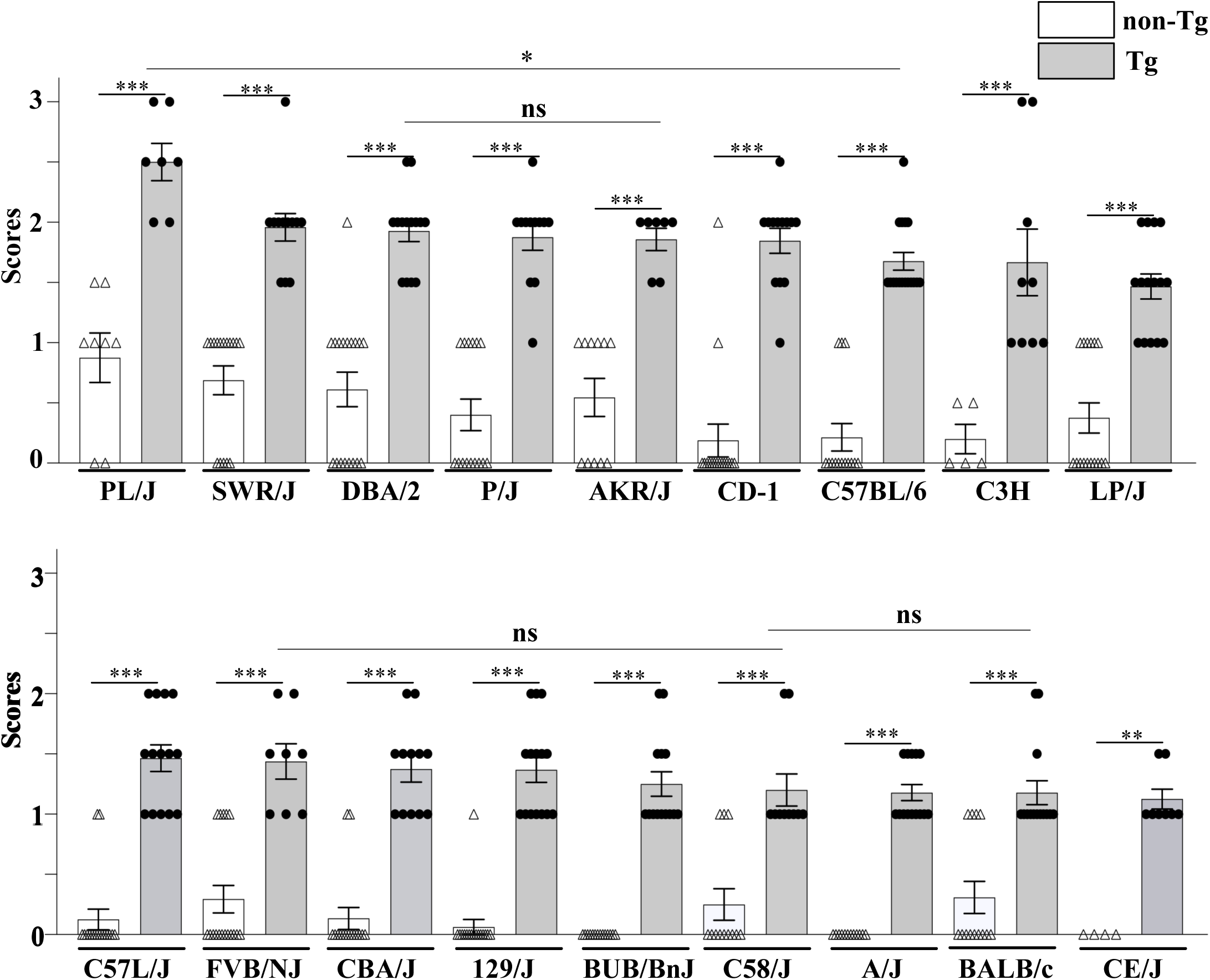
Summary of semi-quantitative analysis of vacuolar myelopathy in F1 MBP/HIV^Wt^ Tg mice. The histograms show the scores of vacuolar lesions for each group of F1 Tg and non-Tg mice sacrified at 14-16 months of age. Each mouse (non-Tg, open triangle; Tg, black circle) received a score, as described in the legend to Fig. 1D) and a mean of the scores (shown as columns) +/- SEM was calculated for each group. Each group comprises 4-18 non-Tg or 7-17 Tg mice. Statistical analysis between Tg genotypes and genetic backgrounds was performed using the 2-way ANOVA using Tukey test for post-hoc pairwise comparison (p-value adjusted for multiple testing with Holm correction).. * p <0.05; ** p <0.01; *** p <0.001; ns, not significant. For complete comparisons of strains, non-Tg *versus* non-Tg and Tg *versus* Tg, see Tables S1 and Table S2, respectively.

In the 17 F1 Tg groups, the size and morphology of the vacuoles did not vary significantly from one background to the other. However, the number of vacuoles in mice from these groups varied greatly. Vacuolar myelopathy was mild in the majority of the F1 mice from CE/J, BALB/c, A/J, C58/J and BUB/BNJ parents **(Figs 1A-D** and **Fig 2)**. Vacuolar disease was mild to moderate in a large proportion of F1 mice from the 129/J, FVB/J and CBA/J parents and moderate to severe in a high percentage of the F1 Tg mice from C57L/J, LP/J, C57BL/6, CD-1 and AKR parents **(Fig 1B**, **Fig 2)**. In most F1 Tg mice from four parents (PL/J, SWR/J, DBA/2 and P/J), the vacuolar lesions were severe to very severe **(Figs 1A-D and Fig 2)**. Further computerized quantitative assessment of vacuolar lesions by image analysis indeed showed significant differences between the more severe (C3H X PL/J)F1 and the less severe (C3H X CE/J)F1 Tg mice **(Fig. 1C,D)**. Such significant differences were also observed in other F1 Tg strains with more severe lesions (PL/J, SWR/J, DBA/J, P/J) compared with those with milder pathology **(Table S2)**.

Together, these data suggest the presence of modifier genes enhancing or decreasing the extent of vacuole formation in a number of F1 mouse strains.

### Development of vacuolar myelopathy in MBP/HIV^Wt^ Tg mice after partial inbreeding on different mouse strains

To further study the effect of these putative modifier genes on the development of vacuolar myelopathy, male (C3H X C3H)F1 MBP/HIV^Wt^ Tg mice were backcrossed for at least 6 generations with females from outbred CD-1 and from nine additional different inbred backgrounds (A/J, AKR/J, BALB/c, C57BL/6, 129/J, CBA/J, C58/J, FVB/NJ, SWR/J). After inbreeding for 6 generations, Tg mice were allowed to age and sacrificed at 6 to 8 months of age for assessment of the vacuolar phenotype relative to that of Tg mice of the C3H/HeN strain. Interestingly, the size of the vacuoles was not uniform in these various strains. Multiple tiny vacuoles designated type I, were observed in 129/J, CD-1, CBA/J, C57BL/6 and SWR/J mice **(Fig 3A** and data not shown), while larger and more irregular vacuoles (Type II) were present in the other strains (C3H/HeN, A/J, FVB/NJ, AKR/J and C58/J (**Fig. 3B** and data not shown). These results suggest the presence of modifier gene(s) altering the size of the vacuoles. This phenotype was not studied further.

**Fig. 3:**
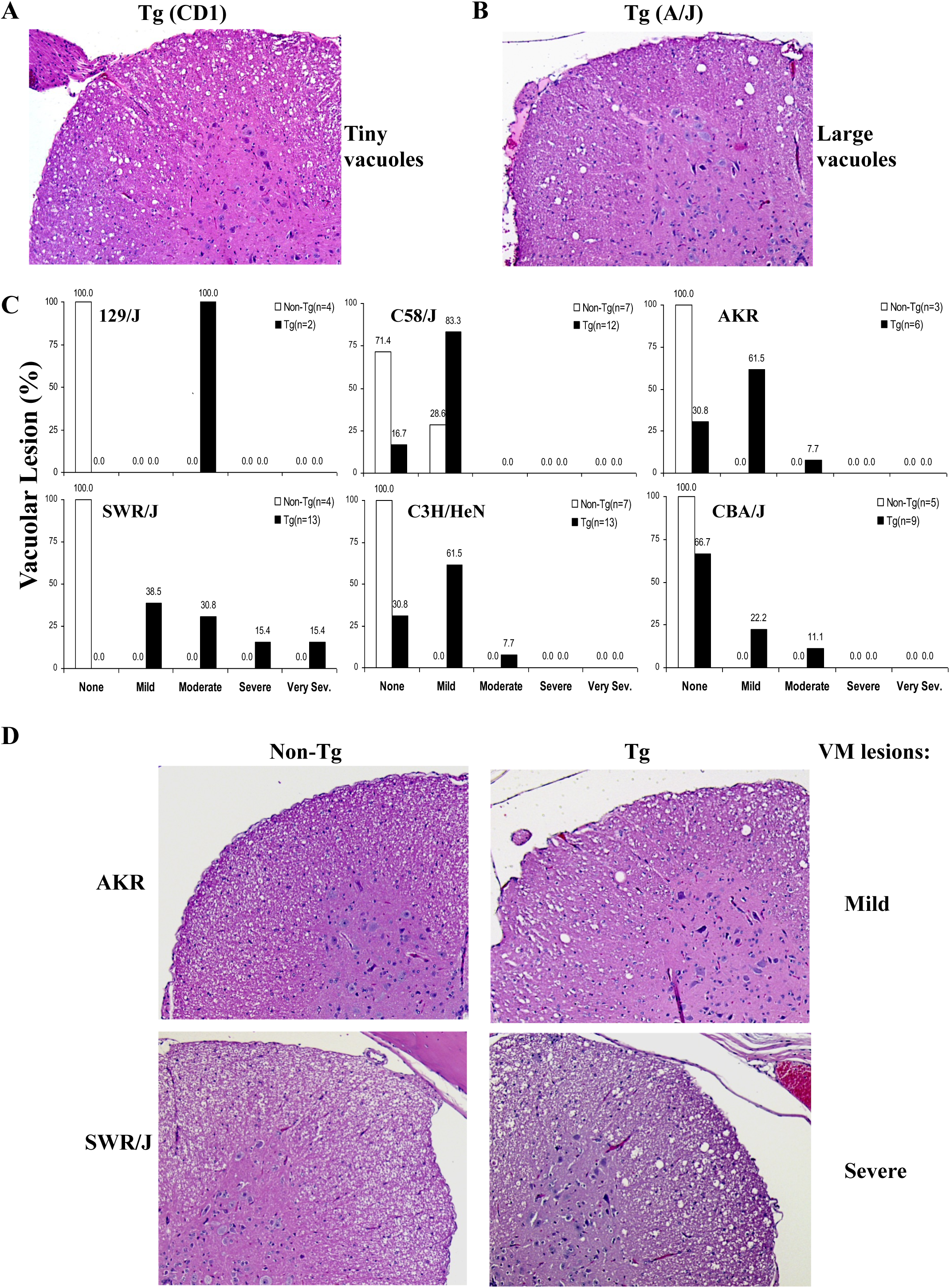
Vacuolar myelopathy in MBP/HIV^Wt^ Tg mice partly inbred into different backgrounds. MBP/HIV^Wt^ Tg mice were bred as heterozygote for at least 6 generations with normal mice of the indicated strains. Groups of Tg and non-Tg mice were generated and sacrified at the age of 6-8 months. **(A,B)** Different morphology of vacuoles. Representative examples of small, numerous and tiny vacuoles (Type 1) in CD-1 MBP/HIV^Wt^ Tg mice **(A)**, and of large vacuoles of the A/J MBP/HIV^Wt^ Tg mice **(B)**. **(C)** Semi-quantitative assessment of vacuolar lesions in partially inbred Tg and non-Tg mice of different strains. Vacuolar lesions were quantitated using a relative score of 0 to 4, as described in the legend to Fig. 1B. **(D)** Light microscopic evaluation of spinal cord of a representative mouse from a strain showing mild (AKR/J) or severe (SWR/J) vacuolar lesions.

When the extent of vacuolar myelopathy (number of vacuoles) was assessed blindly, most Tg mice from a number of strains studied (CBA/J, BALB/c, AKR, C3H/HeN, C57BL/6, C58/J, A/J) were found to develop no or only mild vacuolation after this shorter (6-8 month) latency period **(Figs 3C, D** and **Fig 4)**. Four strains (129/J, CD-1, SWR/J and FVB/NJ ) showed a higher score of vacuolar changes (from mild to very severe) **(Figs 3C, D** and **Fig 4)**. Intriguingly, only a few Tg animals of the 129/J strain were obtained for analysis at the 6^th^ generation, because these Tg animals bred poorly after the 5^th^ generation on this background and the line was eventually lost. These results suggest that behavioral or other physical impairments prevented these 129/J Tg animals to breed properly. Comparative statistical analysis revealed significant differences between Tg strains with more severe lesions (129/J, CD-1, SWR/J, FVB/NJ) and those with milder pathology (AKR/J, BALB/c, C3H, C57BL/6, CBA/J) **(Table S3)**. It is also worth noticing the lower score of the C3H MBP/HIV^Wt^ Tg mice sacrificed at 6-8 months of age (mean score = 0.73) **(Fig 4)** compared to that of the same C3H Tg mice killed at 14-16 months of age (mean score = 1.66) **(Fig 2)** (p = 0.004, unpaired t test), indicating age-related progression of disease, confirming earlier data (37). Together, these resuts suggest the presence of modifier gene(s) less favorable for the development of vacuolar myelopathy in a number of strains (CBA/J, BALB/c, AKR/J, C3H/HeN, C57BL/6, C58/J, A/J) and gene(s) enhancing this phenotype in other inbred strains (FVB/J, SWR/J, 129/J).

**Fig. 4:**
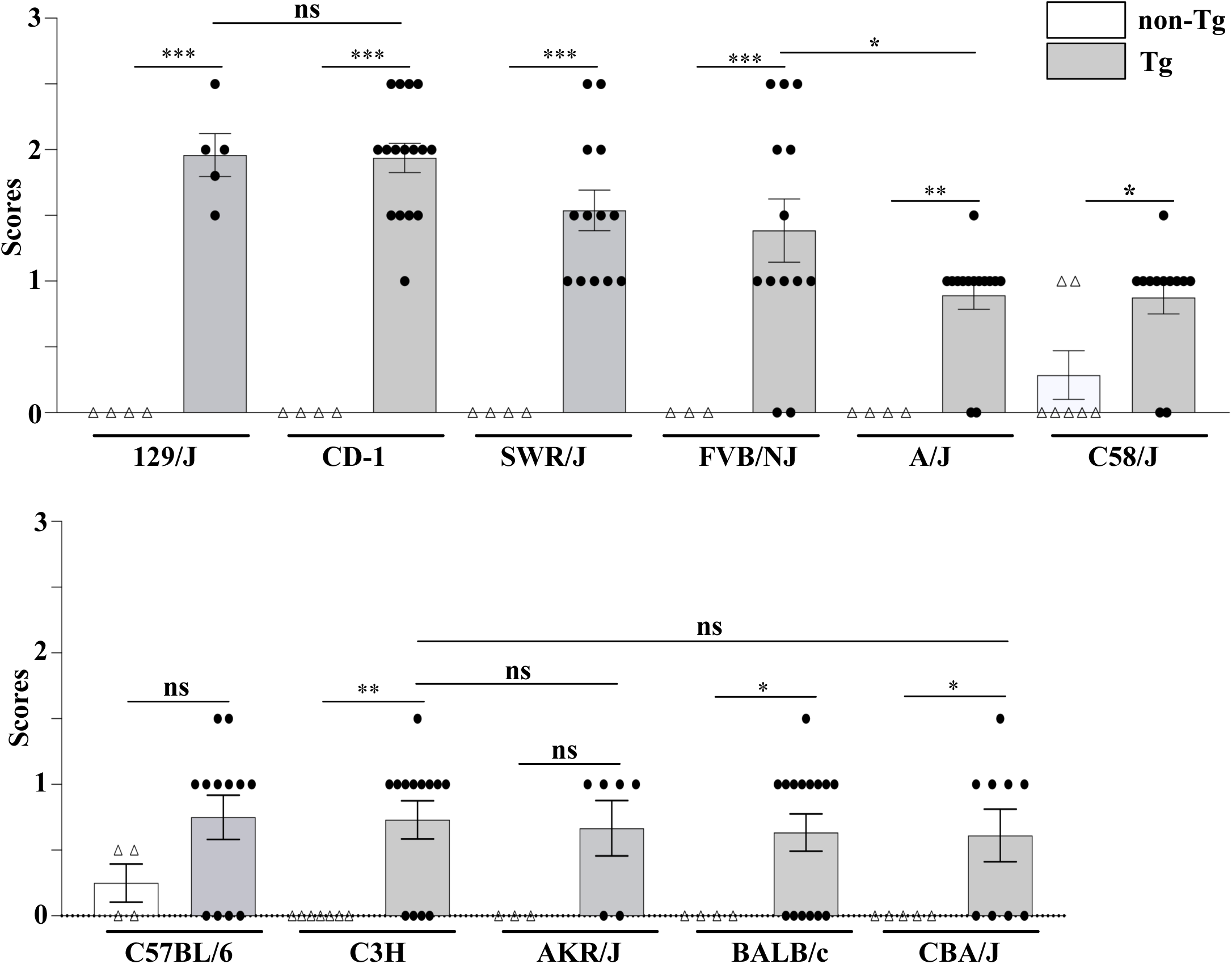
Summary of semi-quantitative analysis of vacuolar myelopathy in MBP/HIV^Wt^ Tg mice partly inbred on different backgrounds. The histograms show the mean scores of vacuolar lesions for each group of partially inbred Tg mice sacrificed at 6-8 months of age. The score was obtained as described in the legend to Fig. 2. Each mouse (non-Tg, open triangle; Tg, black circle) received a score and a mean of the scores (shown as columns) +/- SEM was calculated for each group. Each group comprises 3-7 non-Tg or 5-16 Tg mice. Statistical analysis between Tg genotypes and genetic backgrounds was performed using the 2-way ANOVA using Tukey test for post-hoc pairwise comparison. Since lesions were less severe and scores lower at 6 month of age, only non-adjusted p-values are shown in the figure. For complete comparisons and adjusted p-values of Tg *versus* non-Tg and Tg *versus* Tg, see Table S3. * p <0.05; ** p <0.01; *** p <0.001; ns, not significant.

### Evidence that susceptibility or resistance to vacuolar myelopathy may be a dominant or recessive trait

We explored whether some of the susceptibility or resistance to the development of VM was a dominant or recessive trait. VM was more severe in (C3H X PL/J)F1 than in (C3H X C3H)F1 Tg mice (**Fig 2** and **Table S2**), suggesting that susceptibility was dominant in PL/J mice. This dominant susceptibility phenotype of PL/J Tg mice was also observed in another cross. Indeed, the (CBA/J X PL/J) F1 Tg mice developed a more severe vacuolar myelopathy than the CBA/J Tg mice **(Fig 5)**. In addition, this latter result strongly suggests that resistance to vacuolar myelopathy in CBA/J MBP/HIV^Wt^ Tg mice is recessive in this cross. Similarly, the high susceptibility of 129/J MBP/HIV^Wt^ Tg mice to the development of VM (mean score = 1.96, **Fig 4**) may be recessive, since (C3H X 129/J) F1 Tg mice were less diseased (mean score = 1.37, **Fig 2**) than the 129/J Tg parent mice themselves (p = 0.0095, Three-way ANOVA test), despite being almost 10 months older.

**Fig. 5:**
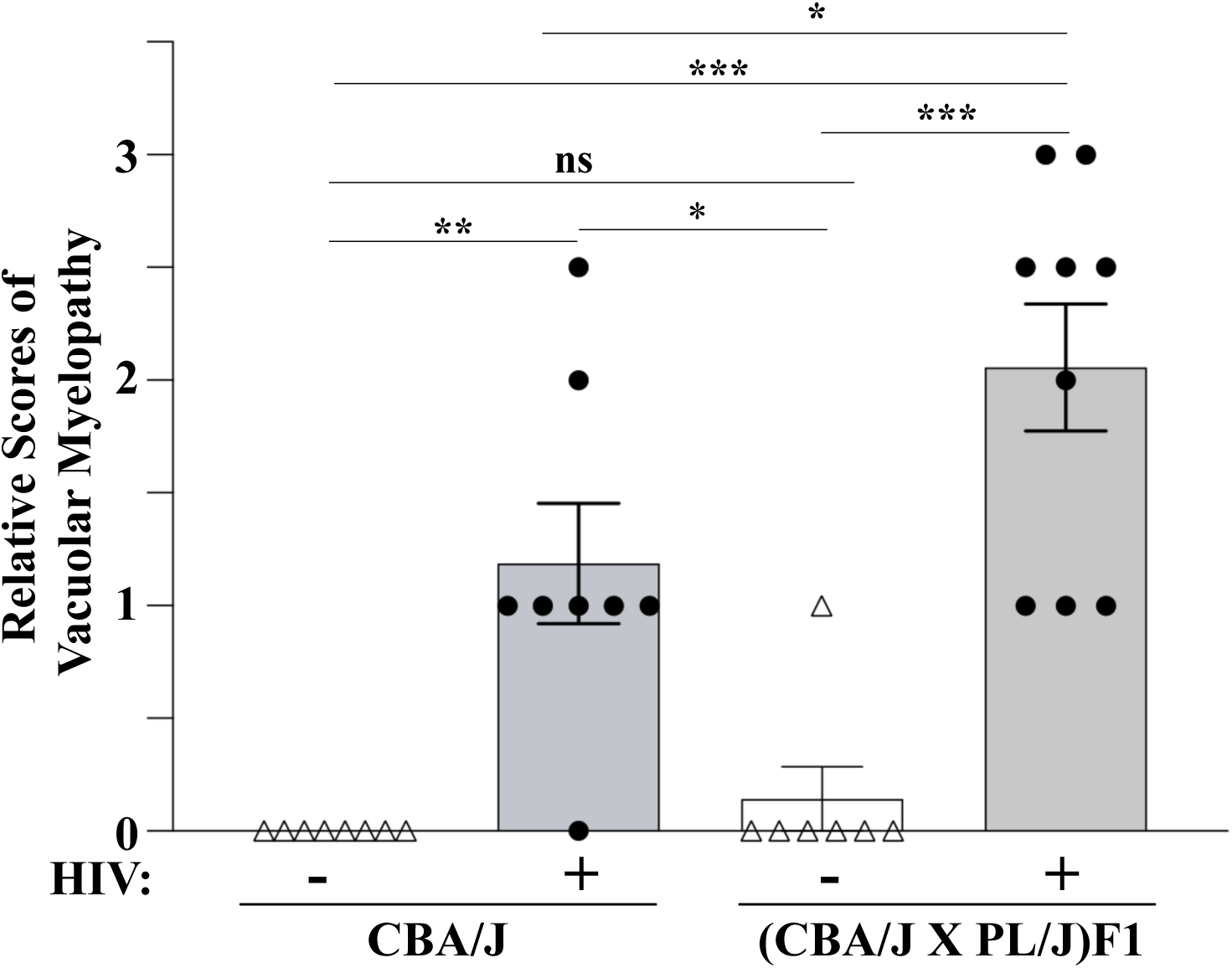
Resistance to vacuolar myelopathy in CBA/J MBP/HIV^Wt^ Tg mice is recessive. Semi-quantitative assessment of vacuolar lesions in 5 month-old CBA/J and (CBA/J X PL/J) F1 Tg mice. Vacuolar lesions were quantitated using a relative score of 0 to 4, as described in the legend to Fig. 1D. Statistical analysis between Tg genotypes and genetic backgrounds was performed using the 2-way ANOVA using Tukey test for post-hoc pairwise comparison (p-value adjusted for multiple testing with Holm correction). * p <0.05; ** p <0.01; *** p <0.001; ns, not significant.

### Expression of HIV-1 Nef in Tg mice from different backgrounds

The variability of the extent of lesions observed here in MBP/HIV^Wt^ Tg mice on different backgrounds could reflect different levels of HIV-1 expression. However, this may not be a likely scenario having reported that Nef expression in oligodendrocytes is sufficient to induce VM and that largely different levels of Nef expression in oligodendrocytes can induce similar levels of pathological changes in C3H/HeN MBP/HIV^Nef^ Tg mice (66). We thus measured the levels of Nef expression in mice from eight distinct backgrounds. Western blot analysis of Nef expression in the brain showed that expression was comparable in Tg mice of most strains tested , with slightly higher levels in CBA/J and (PL/J x C3H)F1 mice (**Fig 6A-C)**. In fact, 129/J mice with the highest score of disease **(Fig 4)** showed lower levels of expression (**Fig 6A)**, whereas CBA/J mice, among the most resistant to vacuolar myelopathy **(Fig 4)** expressed higher levels of Nef (**Fig 6B)**. Therefore, the molecular basis of the variability in the extent of vacuolar disease in different mouse backgrounds does not appear to reside in alteration of transgene HIV-1 expression.

**Fig. 6:**
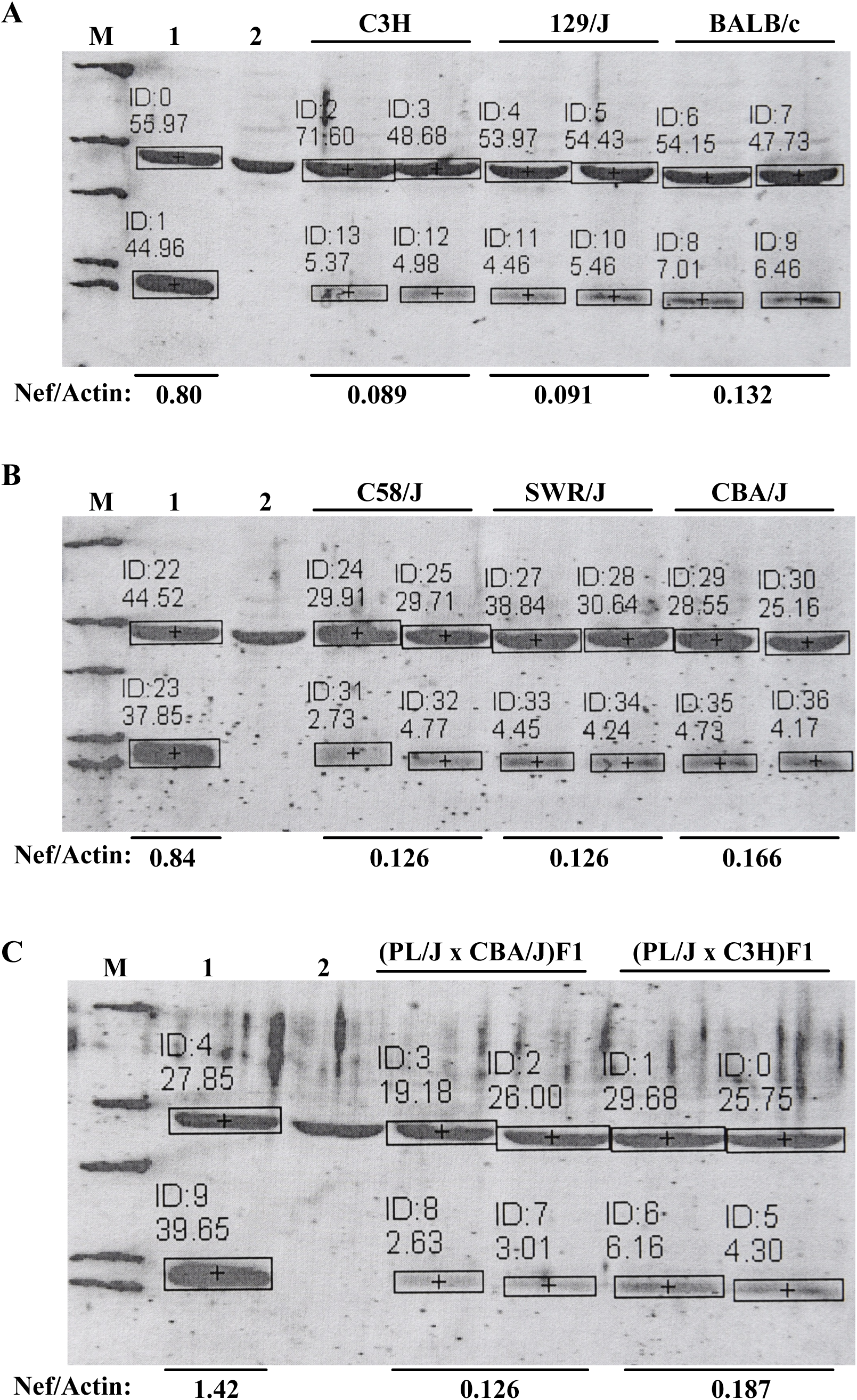
Expression of HIV Nef in different strains of MBP/HIV^Wt^ Tg mice. Protein extracts (100 μg) from the brain of young adult (1-2 month-old) non-Tg C3H and MBP/HIV^Wt^ Tg mice bred on the indicated backgrounds for at least 6 generations were evaluated by Western blotting using rabbit anti-Nef polyclonal antibody. Gels were subsequently washed and reprobed with anti-actin antibody. In each case, Alexa 680-coupled secondary Ab was used to visualized and quantitate fluorescent bands on Li-Cor apparatus. Calculated relative intensities of Nef and actin bands in each sample are shown on the gels. Numbers below the gels represent the Nef/actin mean ratio of these intensities. M, molecular weight markers. Lanes 1 and 2, positive and negative controls representing thymus from CD4C/Nef Tg mice and brain from non-Tg C3H mouse, respectively.

## DISCUSSION

### Quantitative and qualitative host modifier genes of HIV-induced VM in mice

Our data show that the development of VM in Tg mice expressing HIV-1 genes in oligodendrocytes is under the influence of host factors. We took advantage of the large number of mouse strains to partly inbreed the MBP/HIV^Wt^ Tg mice on different backgrounds. This experiment showed that the 129/J, SWR/J and FVB/NJ strains were the most susceptible to this disease among those tested, while three strains (CBA/J, BALB/c and AKR/J) were relatively resistant (Fig 4). Additional F1 crosses between the C3H MBP/HIV^Wt^ Tg mice and 17 different mouse strains revealed that (C3H X CE/J), (C3H X BALB/c) and (C3H X A/J) F1 Tg mice were the most resistant strains (Fig 2), suggesting that resistance was dominant in the CE/J, BALB/c and A/J strains. The same F1 experiment showed that (C3H X PL/J), (C3H X SWR/J), (C3H X DBA/2) and (C3H X P/J) F1 Tg mice developed severe VM, suggesting that the susceptibility observed in PL/J, SWR/J, DBA/2 and P/J MBP/HIV^WT^ Tg mice was dominant in this cross.

Further analysis of the data also suggested the presence of recessive loci. Indeed, although the partly inbred CBA/J MBP/HIV^Wt^ Tg mice were among the most resistant to the development of VM (Fig 4), the (CBA/J X PL/J) MBP/HIV^Wt^ F1 Tg mice developed a more severe VM (Fig 5), suggesting that resistance in CBA/J mice was recessive, at least in this cross. We also noticed that the high susceptibility of 129/J Tg mice to VM disease is likely to be recessive.

Interestingly, these genetic experiments also unraveled an additional phenotype which was not apparent in the C3H MBP/HIV^Wt^ Tg mice previously studied (37, 66). Inbreeding of these Tg mice in specific mouse backgrounds for > 6 generations revealed qualitative differences of the pathological lesions, i.e. the development of very small vacuoles. In some strains (CD-1, 129/J, CBA/J, SWR/J and C57BL/6), the majority of the vacuoles were small (Fig 3A). This contrasts with our findings in other strains (C3H, FVB/NJ, AKR, C58/J and A/J), where most vacuoles were large (Fig 3B) . This also differs from our observations in the F1 experiment where the size of the vacuoles was relatively uniformly moderate from strain to strain. Interestingly, some strains show numerous, but small vacuoles (129/J, CD-1, SWR/J) (Fig 3A,D) whereas others develop few, but large vacuoles (C3H, AKR/J) (Fig 3D). Thus, this qualitative difference seems to segregate independently of the quantitative phenotype (number of vacuoles), suggesting that both phenotypes are most likely controlled by distinct loci. The fact that this “small vacuole” phenotype of CD-1, 129/J, CBA/J, SWR/J and C57BL/6 Tg mice disappeared when these strains were crossed in F1 with the C3H MBP/HIV^Wt^ Tg mice suggests that it is a recessive trait.

These putative modifier genes unmasked in the MBP/HIV^Wt^ Tg mouse model of VM (expressing all HIV genes) are likely to affect the Nef pathway, since Nef expression is especially high in these Tg mice relative to other HIV proteins (37) and since expression of Nef alone in oligodendrocytes of C3H MBP/HIV^Nef^ Tg mice is sufficient to induce VM indistinguishable from that shown here (66).

### Relevance for human disease?

In humans, the development of HIV-associated encephalopathy or cognitive impairment appears to be under genetic influence and a number of genes have been identified (see Introduction). These genes are unlikely to represent the modifier factors which seem at work in MBP/HIV^Wt^ Tg mice, because HIV-associated encephalopathy and VM appear to be two different diseases (2). To our knowledge, no locus nor gene has been identified as modifier of human HIV-associated VM. Hints that modifier genes may be involved in its development of human VM come from studies of rare patients showing atypical forms of VM: either developing concurrently with HIV encephalitis (60, 61) and at a very rapid rate (62), or showing signs of spinal cord injury at initial presentation (60, 63) or lesions affecting predominantly the cervical cord (62) or sparing the posterior column (64). Although some of these atypical VM may be caused by unique HIV-1 variants (42), some others may well reflect the presence of host modifier genes, as highlighted by our results with the MBP/HIV^Wt^ Tg mouse model of VM.

Thus, the relevance of our findings on host determinants for human HIV-associated VM is largely dependent on whether the pathology of VM in MBP/HIV^Wt^ Tg mice faithfully reflects that of human HIV-associated VM. This may be the case. Indeed, although this model shows obvious limitations (no immune response against HIV gene products, large number of oligodendrocytes expressing HIV genes), it shows important similarities to human VM. In both species, the type of vacuoles observed (interlamellar), the topography of the lesions (largely restricted to the white matter tracts of the lower cervical and thoracic spinal cord), the increased number of Mac-1**^+^** macrophages/microglial cells surrounding and within vacuoles as well as the absence of reactive astrogliosis are similar. However, in Tg mice, the anterior and lateral spinal tracts are predominantly affected, whereas in most patients with human HIV-associated VM, the vacuoles are mainly located in the posterior and lateral tracts. Interestingly, in a rare HIV-infected patient with VM, vacuolar changes were most severe in the lateral and ventral spinal tracts, with relative sparing of the posterior columns (64), a pathological distribution very similar to that found in MBP/HIV^Wt^ Tg mice. Such vacuole topography in mice may well reflect rodent specificity, because interlamellar vacuoles in a bat model of vitamin B12 deficiency were also located in the lateral and ventrolateral spinal tracts (67), as in MBP/HIV^Wt^ Tg mice, whereas in human B12 deficiency the vacuoles mainly develop in the dorso-lateral spinal cord (68).

Another critical point for the relevance of this mouse model of HIV-associated VM to human VM is whether the expression of HIV genes in oligodendrocytes reflects infection of oligodendrocytes by HIV-1 in human VM. It is known that human oligodendrocytes in culture can be infected by HIV-1 in vitro (69). However, HIV-1 footprints in oligodendrocytes of infected human CNS tissues have been reported to be undetectable (18, 70–76) or their detection infrequent (77–82) [for review, see (83)]. However, among these latter studies, only a few have included patients with VM (74), and detection was performed on brains and rarely on spinal cords (71, 76), thus possibly missing important features. Also, the identification of infected oligodendrocytes would be especially difficult to prove, because oligodendrocyte-specific markers are not optimal and are expected to be downregulated by HIV expression, as shown in NSG humanized mice (84) and in MBP/HIV^Nef^ Tg mice (66). In addition, it is possible that low levels of HIV expression in oligodendrocytes are sufficient to induce vacuoles, but difficult to detect by standard immunohistochemical and/or *in situ* hybridization techniques. Such low levels of HIV-1 expression in oligodendrocytes have previously been proposed to account for the reactive hyperplasia of oligodendrocytes observed in AIDS patients exhibiting mild myelin damage (80). Consistent with this scenario, we found that even low levels expression of HIV-1 Nef in oligodendrocytes of Tg mice were surprisingly sufficient to elicit VM as severe as with high levels (66), suggesting a rapid saturation by Nef of the involved signaling pathway. Finally, results on animal models of HIV-associated CNS diseases are also consistent with an alternative pathogenesis for VM. Indeed, animal models in which targeted HIV-1 gene expression is systemic [i.e. in transplanted hematopoietic cells (85)] or restricted to macrophage/microglial cells (84, 86–91), neurons (92) or astrocytes (93, 94) develop a number of CNS lesions similar to those found in the brain of HIV-infected patients, namely encephalitis with multinucleated giant cells (86, 87), gliosis (85–87, 89, 93, 94), neuron (84, 87, 89, 90, 92, 94) or blood brain barrier (91) injury [see (95)]. Importantly however, VM with interlamellar vacuoles has not been reported in any of these mouse models. This suggests that the pathogenesis of HIV-associated encephalitis and VM may be different, and in particular that the interlamellar vacuole development in VM may require the expression of HIV genes in a different cell subset, i.e. possibly in oligodendrocytes, as in MBP/HIV^Wt^ Tg mice, the only mouse model of VM to our knowledge.

## Conclusion

Our results establish the existence of a strong genetic basis for the development of VM induced by HIV-1 genes expressed in oligodendrocytes of Tg mice (37). These findings may be relevant to human VM associated with HIV-1 infection, since this mouse model shares many similarities with its human counterpart. Our data also provide the identity of the strains which could be instrumental in the identification of some of these modifier genes. This task is now greatly facilitated by the availability of a large number of single nucleotide polymorphic (SNP) probes and their mapping on several different mouse strains, especially when coupled with classical genetic experiments, as shown (96–98). Such a genetic approach may represent a very promising avenue to identify the relevant key signalling pathways altered by HIV-1 in primary oligodendrocytes.

## ACKNOWLEDGMENTS

This work was supported by grants from the Canadian Institutes of Health Research, HIV/AIDS Research Program to P.J. We thank Ginette Massé, Michel Robitaille, Benoit Laganière, Jean-René Sylvestre, Viviane Beaulieu and Lin Jia for their excellent technical assistance. We are grateful to Annie Lavallée (Histology Core) for cutting tissue sections.

## AUTHORS’ CONTRIBUTIONS

C. H.: designed and performed experiments, analysed data, prepared figures and wrote the paper.

P. J.: designed experiments, analyzed data and wrote the paper.

## SUPPLMENTAL INFORMATION

This manuscript contains three supplemental Tables (S1, S2 and S3).

