## Supplemental Table 1 for "Impact of Host Genetic Background on HIV-1-Induced Vacuolar Myelopathy in Transgenic Mice"

### Table S1: Comparisons of non-Tg vs non-Tg F1 Strains

| Strains Compared | Estimate | p-value | Adjusted p-value (Holm) | Significance |
| --- | --- | --- | --- | --- |
| A/J.NonTg - 129/J.NonTg | -6.25E-02 | 0.695945 | 1 | ns |
| AKR/J.NonTg - 129/J.NonTg | 4.83E-01 | 0.003396 | 0.811687 | ns |
| AKR/J.NonTg - A/J.NonTg | 5.46E-01 | 0.001919 | 0.479804 | ns |
| BALB/c.NonTg - 129/J.NonTg | 2.45E-01 | 0.11739 | 1 | ns |
| BALB/c.NonTg - A/J.NonTg | 3.08E-01 | 0.066983 | 1 | ns |
| BALB/c.NonTg - AKR/J.NonTg | -2.38E-01 | 0.166249 | 1 | ns |
| BUB/BNJ.NonTg - 129/J.NonTg | -6.25E-02 | 0.683423 | 1 | ns |
| BUB/BNJ.NonTg - A/J.NonTg | -6.00E-15 | 1 | 1 | ns |
| BUB/BNJ.NonTg - AKR/J.NonTg | -5.46E-01 | 0.001314 | 0.340393 | ns |
| BUB/BNJ.NonTg - BALB/c.NonTg | -3.08E-01 | 0.056967 | 1 | ns |
| C3H.NonTg - 129/J.NonTg | 1.88E-01 | 0.423324 | 1 | ns |
| C3H.NonTg - A/J.NonTg | 2.50E-01 | 0.30142 | 1 | ns |
| C3H.NonTg - AKR/J.NonTg | -2.96E-01 | 0.227296 | 1 | ns |
| C3H.NonTg - BALB/c.NonTg | -5.77E-02 | 0.809595 | 1 | ns |
| C3H.NonTg - BUB/BNJ.NonTg | 2.50E-01 | 0.292648 | 1 | ns |
| C57BL/6.NonTg - 129/J.NonTg | 1.52E-01 | 0.322234 | 1 | ns |
| C57BL/6.NonTg - A/J.NonTg | 2.14E-01 | 0.193786 | 1 | ns |
| C57BL/6.NonTg - AKR/J.NonTg | -3.31E-01 | 0.050194 | 1 | ns |
| C57BL/6.NonTg - BALB/c.NonTg | -9.34E-02 | 0.562581 | 1 | ns |
| C57BL/6.NonTg - BUB/BNJ.NonTg | 2.14E-01 | 0.176245 | 1 | ns |
| C57BL/6.NonTg - C3H.NonTg | -3.57E-02 | 0.880425 | 1 | ns |
| C57L/J.NonTg - 129/J.NonTg | 6.25E-02 | 0.672947 | 1 | ns |
| C57L/J.NonTg - A/J.NonTg | 1.25E-01 | 0.434575 | 1 | ns |
| C57L/J.NonTg - AKR/J.NonTg | -4.21E-01 | 0.010665 | 1 | ns |
| C57L/J.NonTg - BALB/c.NonTg | -1.83E-01 | 0.243026 | 1 | ns |
| C57L/J.NonTg - BUB/BNJ.NonTg | 1.25E-01 | 0.414873 | 1 | ns |
| C57L/J.NonTg - C3H.NonTg | -1.25E-01 | 0.593416 | 1 | ns |
| C57L/J.NonTg - C57BL/6.NonTg | -8.93E-02 | 0.560226 | 1 | ns |
| C58/J.NonTg - 129/J.NonTg | 1.88E-01 | 0.241381 | 1 | ns |
| C58/J.NonTg - A/J.NonTg | 2.50E-01 | 0.144153 | 1 | ns |
| C58/J.NonTg - AKR/J.NonTg | -2.96E-01 | 0.09153 | 1 | ns |
| C58/J.NonTg - BALB/c.NonTg | -5.77E-02 | 0.730748 | 1 | ns |
| C58/J.NonTg - BUB/BNJ.NonTg | 2.50E-01 | 0.12965 | 1 | ns |
| C58/J.NonTg - C3H.NonTg | 5.33E-15 | 1 | 1 | ns |
| C58/J.NonTg - C57BL/6.NonTg | 3.57E-02 | 0.828371 | 1 | ns |

| | | | | |
|---|---|---|---|---|
| C58/J.NonTg - C57L/J.NonTg | 1.25E-01 | 0.434575 | 1 | ns |
| CBA/J.NonTg - 129/J.NonTg | 7.08E-02 | 0.637929 | 1 | ns |
| CBA/J.NonTg - A/J.NonTg | 1.33E-01 | 0.411197 | 1 | ns |
| CBA/J.NonTg - AKR/J.NonTg | -4.12E-01 | 0.013505 | 1 | ns |
| CBA/J.NonTg - BALB/c.NonTg | -1.74E-01 | 0.272195 | 1 | ns |
| CBA/J.NonTg - BUB/BNJ.NonTg | 1.33E-01 | 0.39175 | 1 | ns |
| CBA/J.NonTg - C3H.NonTg | -1.17E-01 | 0.620584 | 1 | ns |
| CBA/J.NonTg - C57BL/6.NonTg | -8.10E-02 | 0.602972 | 1 | ns |
| CBA/J.NonTg - C57L/J.NonTg | 8.33E-03 | 0.955842 | 1 | ns |
| CBA/J.NonTg - C58/J.NonTg | -1.17E-01 | 0.472059 | 1 | ns |
| CD1.NonTg - 129/J.NonTg | 1.25E-01 | 0.398702 | 1 | ns |
| CD1.NonTg - A/J.NonTg | 1.88E-01 | 0.241381 | 1 | ns |
| CD1.NonTg - AKR/J.NonTg | -3.58E-01 | 0.029537 | 1 | ns |
| CD1.NonTg - BALB/c.NonTg | -1.20E-01 | 0.442238 | 1 | ns |
| CD1.NonTg - BUB/BNJ.NonTg | 1.88E-01 | 0.221552 | 1 | ns |
| CD1.NonTg - C3H.NonTg | -6.25E-02 | 0.789484 | 1 | ns |
| CD1.NonTg - C57BL/6.NonTg | -2.68E-02 | 0.861249 | 1 | ns |
| CD1.NonTg - C57L/J.NonTg | 6.25E-02 | 0.672947 | 1 | ns |
| CD1.NonTg - C58/J.NonTg | -6.25E-02 | 0.695945 | 1 | ns |
| CD1.NonTg - CBA/J.NonTg | 5.42E-02 | 0.718931 | 1 | ns |
| CE/J.NonTg - 129/J.NonTg | -6.25E-02 | 0.789484 | 1 | ns |
| CE/J.NonTg - A/J.NonTg | -2.22E-15 | 1 | 1 | ns |
| CE/J.NonTg - AKR/J.NonTg | -5.46E-01 | 0.02613 | 1 | ns |
| CE/J.NonTg - BALB/c.NonTg | -3.08E-01 | 0.199202 | 1 | ns |
| CE/J.NonTg - BUB/BNJ.NonTg | 3.78E-15 | 1 | 1 | ns |
| CE/J.NonTg - C3H.NonTg | -2.50E-01 | 0.398702 | 1 | ns |
| CE/J.NonTg - C57BL/6.NonTg | -2.14E-01 | 0.366974 | 1 | ns |
| CE/J.NonTg - C57L/J.NonTg | -1.25E-01 | 0.593416 | 1 | ns |
| CE/J.NonTg - C58/J.NonTg | -2.50E-01 | 0.30142 | 1 | ns |
| CE/J.NonTg - CBA/J.NonTg | -1.33E-01 | 0.571588 | 1 | ns |
| CE/J.NonTg - CD1.NonTg | -1.88E-01 | 0.423324 | 1 | ns |
| DBA/2.NonTg - 129/J.NonTg | 5.49E-01 | 0.000157 | 0.045747 | * |
| DBA/2.NonTg - A/J.NonTg | 6.11E-01 | 0.000104 | 0.031068 | * |
| DBA/2.NonTg - AKR/J.NonTg | 6.57E-02 | 0.682064 | 1 | ns |
| DBA/2.NonTg - BALB/c.NonTg | 3.03E-01 | 0.047032 | 1 | ns |
| DBA/2.NonTg - BUB/BNJ.NonTg | 6.11E-01 | 5.02E-05 | 0.015198 | * |
| DBA/2.NonTg - C3H.NonTg | 3.61E-01 | 0.119286 | 1 | ns |
| DBA/2.NonTg - C57BL/6.NonTg | 3.97E-01 | 0.008095 | 1 | ns |
| DBA/2.NonTg - C57L/J.NonTg | 4.86E-01 | 0.000792 | 0.212927 | ns |
| DBA/2.NonTg - C58/J.NonTg | 3.61E-01 | 0.021081 | 1 | ns |

| | | | | |
|---|---|---|---|---|
| DBA/2.NonTg - CBA/J.NonTg | 4.78E-01 | 0.001183 | 0.308753 | ns |
| DBA/2.NonTg - CD1.NonTg | 4.24E-01 | 0.0034 | 0.811687 | ns |
| DBA/2.NonTg - CE/J.NonTg | 6.11E-01 | 0.008561 | 1 | ns |
| FVB/NJ.NonTg - 129/J.NonTg | 2.32E-01 | 0.112837 | 1 | ns |
| FVB/NJ.NonTg - A/J.NonTg | 2.94E-01 | 0.063028 | 1 | ns |
| FVB/NJ.NonTg - AKR/J.NonTg | -2.51E-01 | 0.121413 | 1 | ns |
| FVB/NJ.NonTg - BALB/c.NonTg | -1.36E-02 | 0.929889 | 1 | ns |
| FVB/NJ.NonTg - BUB/BNJ.NonTg | 2.94E-01 | 0.052171 | 1 | ns |
| FVB/NJ.NonTg - C3H.NonTg | 4.41E-02 | 0.849639 | 1 | ns |
| FVB/NJ.NonTg - C57BL/6.NonTg | 7.98E-02 | 0.597397 | 1 | ns |
| FVB/NJ.NonTg - C57L/J.NonTg | 1.69E-01 | 0.246646 | 1 | ns |
| FVB/NJ.NonTg - C58/J.NonTg | 4.41E-02 | 0.779925 | 1 | ns |
| FVB/NJ.NonTg - CBA/J.NonTg | 1.61E-01 | 0.278756 | 1 | ns |
| FVB/NJ.NonTg - CD1.NonTg | 1.07E-01 | 0.46494 | 1 | ns |
| FVB/NJ.NonTg - CE/J.NonTg | 2.94E-01 | 0.206705 | 1 | ns |
| FVB/NJ.NonTg - DBA/2.NonTg | -3.17E-01 | 0.025641 | 1 | ns |
| LP/J.NonTg - 129/J.NonTg | 3.13E-01 | 0.03528 | 1 | ns |
| LP/J.NonTg - A/J.NonTg | 3.75E-01 | 0.019423 | 1 | ns |
| LP/J.NonTg - AKR/J.NonTg | -1.71E-01 | 0.298995 | 1 | ns |
| LP/J.NonTg - BALB/c.NonTg | 6.73E-02 | 0.66689 | 1 | ns |
| LP/J.NonTg - BUB/BNJ.NonTg | 3.75E-01 | 0.014757 | 1 | ns |
| LP/J.NonTg - C3H.NonTg | 1.25E-01 | 0.593416 | 1 | ns |
| LP/J.NonTg - C57BL/6.NonTg | 1.61E-01 | 0.294624 | 1 | ns |
| LP/J.NonTg - C57L/J.NonTg | 2.50E-01 | 0.091849 | 1 | ns |
| LP/J.NonTg - C58/J.NonTg | 1.25E-01 | 0.434575 | 1 | ns |
| LP/J.NonTg - CBA/J.NonTg | 2.42E-01 | 0.10887 | 1 | ns |
| LP/J.NonTg - CD1.NonTg | 1.88E-01 | 0.205787 | 1 | ns |
| LP/J.NonTg - CE/J.NonTg | 3.75E-01 | 0.109712 | 1 | ns |
| LP/J.NonTg - DBA/2.NonTg | -2.36E-01 | 0.101342 | 1 | ns |
| LP/J.NonTg - FVB/NJ.NonTg | 8.09E-02 | 0.579286 | 1 | ns |
| P/J.NonTg - 129/J.NonTg | 3.38E-01 | 0.025364 | 1 | ns |
| P/J.NonTg - A/J.NonTg | 4.00E-01 | 0.013994 | 1 | ns |
| P/J.NonTg - AKR/J.NonTg | -1.46E-01 | 0.381773 | 1 | ns |
| P/J.NonTg - BALB/c.NonTg | 9.23E-02 | 0.56083 | 1 | ns |
| P/J.NonTg - BUB/BNJ.NonTg | 4.00E-01 | 0.010457 | 1 | ns |
| P/J.NonTg - C3H.NonTg | 1.50E-01 | 0.524518 | 1 | ns |
| P/J.NonTg - C57BL/6.NonTg | 1.86E-01 | 0.233098 | 1 | ns |
| P/J.NonTg - C57L/J.NonTg | 2.75E-01 | 0.068211 | 1 | ns |
| P/J.NonTg - C58/J.NonTg | 1.50E-01 | 0.355271 | 1 | ns |
| P/J.NonTg - CBA/J.NonTg | 2.67E-01 | 0.081717 | 1 | ns |

| | | | | |
|---|---|---|---|---|
| P/J.NonTg - CD1.NonTg | 2.13E-01 | 0.158455 | 1 | ns |
| P/J.NonTg - CE/J.NonTg | 4.00E-01 | 0.090163 | 1 | ns |
| P/J.NonTg - DBA/2.NonTg | -2.11E-01 | 0.149797 | 1 | ns |
| P/J.NonTg - FVB/NJ.NonTg | 1.06E-01 | 0.475501 | 1 | ns |
| P/J.NonTg - LP/J.NonTg | 2.50E-02 | 0.868069 | 1 | ns |
| PL/J.NonTg - 129/J.NonTg | 8.13E-01 | 9.50E-06 | 0.003108 | ** |
| PL/J.NonTg - A/J.NonTg | 8.75E-01 | 6.13E-06 | 0.002036 | ** |
| PL/J.NonTg - AKR/J.NonTg | 3.30E-01 | 0.090887 | 1 | ns |
| PL/J.NonTg - BALB/c.NonTg | 5.67E-01 | 0.002712 | 0.661822 | ns |
| PL/J.NonTg - BUB/BNJ.NonTg | 8.75E-01 | 3.27E-06 | 0.001107 | ** |
| PL/J.NonTg - C3H.NonTg | 6.25E-01 | 0.015155 | 1 | ns |
| PL/J.NonTg - C57BL/6.NonTg | 6.61E-01 | 0.00041 | 0.112846 | ns |
| PL/J.NonTg - C57L/J.NonTg | 7.50E-01 | 4.23E-05 | 0.012942 | * |
| PL/J.NonTg - C58/J.NonTg | 6.25E-01 | 0.001157 | 0.303183 | ns |
| PL/J.NonTg - CBA/J.NonTg | 7.42E-01 | 6.16E-05 | 0.018606 | * |
| PL/J.NonTg - CD1.NonTg | 6.88E-01 | 0.00017 | 0.048892 | * |
| PL/J.NonTg - CE/J.NonTg | 8.75E-01 | 0.000702 | 0.191033 | ns |
| PL/J.NonTg - DBA/2.NonTg | 2.64E-01 | 0.138579 | 1 | ns |
| PL/J.NonTg - FVB/NJ.NonTg | 5.81E-01 | 0.001303 | 0.338773 | ns |
| PL/J.NonTg - LP/J.NonTg | 5.00E-01 | 0.006051 | 1 | ns |
| PL/J.NonTg - P/J.NonTg | 4.75E-01 | 0.009863 | 1 | ns |
| SWR/J.NonTg - 129/J.NonTg | 6.25E-01 | 2.95E-05 | 0.009204 | ** |
| SWR/J.NonTg - A/J.NonTg | 6.88E-01 | 2.11E-05 | 0.006746 | ** |
| SWR/J.NonTg - AKR/J.NonTg | 1.42E-01 | 0.386674 | 1 | ns |
| SWR/J.NonTg - BALB/c.NonTg | 3.80E-01 | 0.015499 | 1 | ns |
| SWR/J.NonTg - BUB/BNJ.NonTg | 6.88E-01 | 9.28E-06 | 0.003044 | * |
| SWR/J.NonTg - C3H.NonTg | 4.38E-01 | 0.062176 | 1 | ns |
| SWR/J.NonTg - C57BL/6.NonTg | 4.73E-01 | 0.002138 | 0.532264 | ns |
| SWR/J.NonTg - C57L/J.NonTg | 5.63E-01 | 0.000165 | 0.047753 | * |
| SWR/J.NonTg - C58/J.NonTg | 4.38E-01 | 0.006456 | 1 | ns |
| SWR/J.NonTg - CBA/J.NonTg | 5.54E-01 | 0.000259 | 0.073179 | ns |
| SWR/J.NonTg - CD1.NonTg | 5.00E-01 | 0.000795 | 0.212927 | ns |
| SWR/J.NonTg - CE/J.NonTg | 6.88E-01 | 0.00348 | 0.824677 | ns |
| SWR/J.NonTg - DBA/2.NonTg | 7.64E-02 | 0.595535 | 1 | ns |
| SWR/J.NonTg - FVB/NJ.NonTg | 3.93E-01 | 0.007246 | 1 | ns |
| SWR/J.NonTg - LP/J.NonTg | 3.13E-01 | 0.03528 | 1 | ns |
| SWR/J.NonTg - P/J.NonTg | 2.88E-01 | 0.056631 | 1 | ns |
| SWR/J.NonTg - PL/J.NonTg | -1.88E-01 | 0.30142 | 1 | ns |

**Table S1: Comparisons of non-Tg vs non-Tg F1 Strains.**

Statistical comparisons were performed using the 2-way ANOVA test with adjusted p-value by the Holm method. All pair-wise comparisons were assessed as described in legend to Fig 1.

* $p < 0.05$; ** $p < 0.01$; *** $p < 0.001$; ns, not significant.
