## Supplemental Table 2 for "Impact of Host Genetic Background on HIV-1-Induced Vacuolar Myelopathy in Transgenic Mice"

### Table S2: Comparisons of Tg vs Tg F1 Strains

| Strains Compared | Estimate | p-value | Adjusted p-value (Holm) | Significance |
| --- | --- | --- | --- | --- |
| A/J.Tg vs 129/J.Tg | -0.19 | 0.227171 | 1 | ns |
| AKR/J.Tg vs 129/J.Tg | 0.49 | 0.010808 | 1 | ns |
| AKR/J.Tg vs A/J.Tg | 0.68 | 0.00051 | 0.13987 | ns |
| BALB/c.Tg vs 129/J.Tg | -0.19 | 0.227171 | 1 | ns |
| BALB/c.Tg vs A/J.Tg | 0.00 | 1 | 1 | ns |
| BALB/c.Tg vs AKR/J.Tg | -0.68 | 0.00051 | 0.13987 | ns |
| BUB/BNJ.Tg vs 129/J.Tg | -0.12 | 0.453574 | 1 | ns |
| BUB/BNJ.Tg vs A/J.Tg | 0.07 | 0.651814 | 1 | ns |
| BUB/BNJ.Tg vs AKR/J.Tg | -0.61 | 0.001847 | 0.463481 | ns |
| BUB/BNJ.Tg vs BALB/c.Tg | 0.07 | 0.651814 | 1 | ns |
| C3H.Tg vs 129/J.Tg | 0.30 | 0.08985 | 1 | ns |
| C3H.Tg vs A/J.Tg | 0.49 | 0.006606 | 1 | ns |
| C3H.Tg vs AKR/J.Tg | -0.19 | 0.366974 | 1 | ns |
| C3H.Tg vs BALB/c.Tg | 0.49 | 0.006606 | 1 | ns |
| C3H.Tg vs BUB/BNJ.Tg | 0.42 | 0.020267 | 1 | ns |
| C57BL/6.Tg vs 129/J.Tg | 0.31 | 0.03725 | 1 | ns |
| C57BL/6.Tg vs A/J.Tg | 0.50 | 0.001063 | 0.280619 | ns |
| C57BL/6.Tg vs AKR/J.Tg | -0.18 | 0.336954 | 1 | ns |
| C57BL/6.Tg vs BALB/c.Tg | 0.50 | 0.001063 | 0.280619 | ns |
| C57BL/6.Tg vs BUB/BNJ.Tg | 0.43 | 0.004977 | 1 | ns |
| C57BL/6.Tg vs C3H.Tg | 0.01 | 0.954709 | 1 | ns |
| C57L/J.Tg vs 129/J.Tg | 0.10 | 0.530547 | 1 | ns |
| C57L/J.Tg vs A/J.Tg | 0.29 | 0.071597 | 1 | ns |
| C57L/J.Tg vs AKR/J.Tg | -0.39 | 0.043209 | 1 | ns |
| C57L/J.Tg vs BALB/c.Tg | 0.29 | 0.071597 | 1 | ns |
| C57L/J.Tg vs BUB/BNJ.Tg | 0.21 | 0.176245 | 1 | ns |
| C57L/J.Tg vs C3H.Tg | -0.20 | 0.258342 | 1 | ns |
| C57L/J.Tg vs C57BL/6.Tg | -0.21 | 0.160815 | 1 | ns |
| C58/J.Tg vs 129/J.Tg | -0.17 | 0.329877 | 1 | ns |
| C58/J.Tg vs A/J.Tg | 0.02 | 0.901638 | 1 | ns |
| C58/J.Tg vs AKR/J.Tg | -0.66 | 0.00155 | 0.395149 | ns |
| C58/J.Tg vs BALB/c.Tg | 0.02 | 0.901638 | 1 | ns |
| C58/J.Tg vs BUB/BNJ.Tg | -0.05 | 0.773063 | 1 | ns |
| C58/J.Tg vs C3H.Tg | -0.47 | 0.015651 | 1 | ns |
| C58/J.Tg vs C57BL/6.Tg | -0.48 | 0.004494 | 1 | ns |
| C58/J.Tg vs C57L/J.Tg | -0.26 | 0.12796 | 1 | ns |

| | | | | |
|---|---|---|---|---|
| CBA/J.Tg vs 129/J.Tg | 0.01 | 0.959021 | 1 | ns |
| CBA/J.Tg vs A/J.Tg | 0.20 | 0.23351 | 1 | ns |
| CBA/J.Tg vs AKR/J.Tg | -0.48 | 0.015845 | 1 | ns |
| CBA/J.Tg vs BALB/c.Tg | 0.20 | 0.23351 | 1 | ns |
| CBA/J.Tg vs BUB/BNJ.Tg | 0.13 | 0.448135 | 1 | ns |
| CBA/J.Tg vs C3H.Tg | -0.29 | 0.114753 | 1 | ns |
| CBA/J.Tg vs C57BL/6.Tg | -0.30 | 0.056746 | 1 | ns |
| CBA/J.Tg vs C57L/J.Tg | -0.09 | 0.587889 | 1 | ns |
| CBA/J.Tg vs C58/J.Tg | 0.18 | 0.329329 | 1 | ns |
| CD1.Tg vs 129/J.Tg | 0.48 | 0.002653 | 0.649926 | ns |
| CD1.Tg vs A/J.Tg | 0.67 | 4.18E-05 | 0.012872 | * |
| CD1.Tg vs AKR/J.Tg | -0.01 | 0.95536 | 1 | ns |
| CD1.Tg vs BALB/c.Tg | 0.67 | 4.18E-05 | 0.012872 | * |
| CD1.Tg vs BUB/BNJ.Tg | 0.60 | 0.000246 | 0.069627 | ns |
| CD1.Tg vs C3H.Tg | 0.18 | 0.323212 | 1 | ns |
| CD1.Tg vs C57BL/6.Tg | 0.17 | 0.271763 | 1 | ns |
| CD1.Tg vs C57L/J.Tg | 0.38 | 0.01829 | 1 | ns |
| CD1.Tg vs C58/J.Tg | 0.65 | 0.000273 | 0.076546 | ns |
| CD1.Tg vs CBA/J.Tg | 0.47 | 0.005152 | 1 | ns |
| CE/J.Tg vs 129/J.Tg | -0.24 | 0.187891 | 1 | ns |
| CE/J.Tg vs A/J.Tg | -0.05 | 0.772859 | 1 | ns |
| CE/J.Tg vs AKR/J.Tg | -0.73 | 0.000793 | 0.212927 | ns |
| CE/J.Tg vs BALB/c.Tg | -0.05 | 0.772859 | 1 | ns |
| CE/J.Tg vs BUB/BNJ.Tg | -0.13 | 0.500733 | 1 | ns |
| CE/J.Tg vs C3H.Tg | -0.54 | 0.00803 | 1 | ns |
| CE/J.Tg vs C57BL/6.Tg | -0.55 | 0.002255 | 0.559299 | ns |
| CE/J.Tg vs C57L/J.Tg | -0.34 | 0.068081 | 1 | ns |
| CE/J.Tg vs C58/J.Tg | -0.08 | 0.705764 | 1 | ns |
| CE/J.Tg vs CBA/J.Tg | -0.25 | 0.191333 | 1 | ns |
| CE/J.Tg vs CD1.Tg | -0.72 | 0.000145 | 0.042526 | * |
| DBA/2.Tg vs 129/J.Tg | 0.56 | 0.00034 | 0.094406 | ns |
| DBA/2.Tg vs A/J.Tg | 0.75 | 2.92E-06 | 0.001004 | * |
| DBA/2.Tg vs AKR/J.Tg | 0.07 | 0.712535 | 1 | ns |
| DBA/2.Tg vs BALB/c.Tg | 0.75 | 2.92E-06 | 0.001004 | * |
| DBA/2.Tg vs BUB/BNJ.Tg | 0.68 | 2.22E-05 | 0.007053 | * |
| DBA/2.Tg vs C3H.Tg | 0.26 | 0.143739 | 1 | ns |
| DBA/2.Tg vs C57BL/6.Tg | 0.25 | 0.095847 | 1 | ns |
| DBA/2.Tg vs C57L/J.Tg | 0.46 | 0.003518 | 0.83025 | ns |
| DBA/2.Tg vs C58/J.Tg | 0.73 | 3.20E-05 | 0.009929 | * |
| DBA/2.Tg vs CBA/J.Tg | 0.55 | 0.000844 | 0.224574 | ns |

| | | | | |
|---|---|---|---|---|
| DBA/2.Tg vs CD1.Tg | 0.08 | 0.60941 | 1 | ns |
| DBA/2.Tg vs CE/J.Tg | 0.80 | 1.85E-05 | 0.005943 | * |
| FVB/NJ.Tg vs 129/J.Tg | 0.07 | 0.699245 | 1 | ns |
| FVB/NJ.Tg vs A/J.Tg | 0.26 | 0.163462 | 1 | ns |
| FVB/NJ.Tg vs AKR/J.Tg | -0.42 | 0.053366 | 1 | ns |
| FVB/NJ.Tg vs BALB/c.Tg | 0.26 | 0.163462 | 1 | ns |
| FVB/NJ.Tg vs BUB/BNJ.Tg | 0.19 | 0.312657 | 1 | ns |
| FVB/NJ.Tg vs C3H.Tg | -0.23 | 0.260421 | 1 | ns |
| FVB/NJ.Tg vs C57BL/6.Tg | -0.24 | 0.183646 | 1 | ns |
| FVB/NJ.Tg vs C57L/J.Tg | -0.03 | 0.885244 | 1 | ns |
| FVB/NJ.Tg vs C58/J.Tg | 0.24 | 0.232221 | 1 | ns |
| FVB/NJ.Tg vs CBA/J.Tg | 0.06 | 0.743686 | 1 | ns |
| FVB/NJ.Tg vs CD1.Tg | -0.41 | 0.030341 | 1 | ns |
| FVB/NJ.Tg vs CE/J.Tg | 0.31 | 0.136083 | 1 | ns |
| FVB/NJ.Tg vs DBA/2.Tg | -0.49 | 0.008415 | 1 | ns |
| LP/J.Tg vs 129/J.Tg | 0.10 | 0.513224 | 1 | ns |
| LP/J.Tg vs A/J.Tg | 0.29 | 0.064666 | 1 | ns |
| LP/J.Tg vs AKR/J.Tg | -0.39 | 0.042145 | 1 | ns |
| LP/J.Tg vs BALB/c.Tg | 0.29 | 0.064666 | 1 | ns |
| LP/J.Tg vs BUB/BNJ.Tg | 0.22 | 0.164309 | 1 | ns |
| LP/J.Tg vs C3H.Tg | -0.20 | 0.257685 | 1 | ns |
| LP/J.Tg vs C57BL/6.Tg | -0.21 | 0.157762 | 1 | ns |
| LP/J.Tg vs C57L/J.Tg | 0.00 | 0.987792 | 1 | ns |
| LP/J.Tg vs C58/J.Tg | 0.27 | 0.11933 | 1 | ns |
| LP/J.Tg vs CBA/J.Tg | 0.09 | 0.572005 | 1 | ns |
| LP/J.Tg vs CD1.Tg | -0.38 | 0.017154 | 1 | ns |
| LP/J.Tg vs CE/J.Tg | 0.34 | 0.062912 | 1 | ns |
| LP/J.Tg vs DBA/2.Tg | -0.46 | 0.00315 | 0.759075 | ns |
| LP/J.Tg vs FVB/NJ.Tg | 0.03 | 0.873596 | 1 | ns |
| P/J.Tg vs 129/J.Tg | 0.51 | 0.001833 | 0.461888 | ns |
| P/J.Tg vs A/J.Tg | 0.70 | 2.88E-05 | 0.009029 | * |
| P/J.Tg vs AKR/J.Tg | 0.02 | 0.928555 | 1 | ns |
| P/J.Tg vs BALB/c.Tg | 0.70 | 2.88E-05 | 0.009029 | * |
| P/J.Tg vs BUB/BNJ.Tg | 0.63 | 0.000169 | 0.048603 | * |
| P/J.Tg vs C3H.Tg | 0.21 | 0.259579 | 1 | ns |
| P/J.Tg vs C57BL/6.Tg | 0.20 | 0.209029 | 1 | ns |
| P/J.Tg vs C57L/J.Tg | 0.41 | 0.012995 | 1 | ns |
| P/J.Tg vs C58/J.Tg | 0.68 | 0.000189 | 0.054082 | ns |
| P/J.Tg vs CBA/J.Tg | 0.50 | 0.003616 | 0.849715 | ns |
| P/J.Tg vs CD1.Tg | 0.03 | 0.863379 | 1 | ns |

| | | | | |
|---|---|---|---|---|
| P/J.Tg vs CE/J.Tg | 0.75 | 0.000101 | 0.030179 | * |
| P/J.Tg vs DBA/2.Tg | -0.05 | 0.745049 | 1 | ns |
| P/J.Tg vs FVB/NJ.Tg | 0.44 | 0.0225 | 1 | ns |
| P/J.Tg vs LP/J.Tg | 0.41 | 0.012134 | 1 | ns |
| PL/J.Tg vs 129/J.Tg | 1.13 | 6.89E-09 | 0.00000275 | *** |
| PL/J.Tg vs A/J.Tg | 1.32 | 3.20E-11 | 1.42E-08 | *** |
| PL/J.Tg vs AKR/J.Tg | 0.64 | 0.004264 | 0.993481 | ns |
| PL/J.Tg vs BALB/c.Tg | 1.32 | 3.20E-11 | 1.42E-08 | *** |
| PL/J.Tg vs BUB/BNJ.Tg | 1.25 | 3.07E-10 | 0.00000013 | *** |
| PL/J.Tg vs C3H.Tg | 0.83 | 9.13E-05 | 0.027397 | * |
| PL/J.Tg vs C57BL/6.Tg | 0.82 | 1.49E-05 | 0.004834 | * |
| PL/J.Tg vs C57L/J.Tg | 1.04 | 1.48E-07 | 0.0000548 | *** |
| PL/J.Tg vs C58/J.Tg | 1.30 | 7.44E-10 | 0.000000311 | *** |
| PL/J.Tg vs CBA/J.Tg | 1.13 | 2.94E-08 | 0.0000113 | *** |
| PL/J.Tg vs CD1.Tg | 0.65 | 0.000937 | 0.248377 | ns |
| PL/J.Tg vs CE/J.Tg | 1.38 | 5.70E-10 | 0.00000024 | *** |
| PL/J.Tg vs DBA/2.Tg | 0.57 | 0.003361 | 0.806634 | ns |
| PL/J.Tg vs FVB/NJ.Tg | 1.06 | 1.34E-06 | 0.000468 | ** |
| PL/J.Tg vs LP/J.Tg | 1.03 | 1.16E-07 | 0.0000428 | *** |
| PL/J.Tg vs P/J.Tg | 0.63 | 0.001809 | 0.457732 | ns |
| SWR/J.Tg vs 129/J.Tg | 0.59 | 0.000295 | 0.082367 | ns |
| SWR/J.Tg vs A/J.Tg | 0.78 | 2.99E-06 | 0.00102 | ** |
| SWR/J.Tg vs AKR/J.Tg | 0.10 | 0.611441 | 1 | ns |
| SWR/J.Tg vs BALB/c.Tg | 0.78 | 2.99E-06 | 0.00102 | ** |
| SWR/J.Tg vs BUB/BNJ.Tg | 0.71 | 2.11E-05 | 0.006746 | ** |
| SWR/J.Tg vs C3H.Tg | 0.29 | 0.114753 | 1 | ns |
| SWR/J.Tg vs C57BL/6.Tg | 0.28 | 0.074776 | 1 | ns |
| SWR/J.Tg vs C57L/J.Tg | 0.49 | 0.002854 | 0.693641 | ns |
| SWR/J.Tg vs C58/J.Tg | 0.76 | 2.85E-05 | 0.008984 | ** |
| SWR/J.Tg vs CBA/J.Tg | 0.58 | 0.000702 | 0.191033 | ns |
| SWR/J.Tg vs CD1.Tg | 0.11 | 0.503489 | 1 | ns |
| SWR/J.Tg vs CE/J.Tg | 0.83 | 1.62E-05 | 0.005242 | ** |
| SWR/J.Tg vs DBA/2.Tg | 0.03 | 0.856634 | 1 | ns |
| SWR/J.Tg vs FVB/NJ.Tg | 0.52 | 0.006669 | 1 | ns |
| SWR/J.Tg vs LP/J.Tg | 0.49 | 0.00257 | 0.632137 | ns |
| SWR/J.Tg vs P/J.Tg | 0.08 | 0.625983 | 1 | ns |
| SWR/J.Tg vs PL/J.Tg | -0.54 | 0.006773 | 1 | ns |

**Table S2: Comparisons of Tg vs Tg F1 Strains.**

Statistical comparisons were performed using the 2-way ANOVA test with adjusted p-value by the Holm method. All pair-wise comparisons were assessed as described in legend to Fig 1.

* $p < 0.05$; ** $p < 0.01$; *** $p < 0.001$; ns, not significant.
