## Supplemental Table 3 for "Impact of Host Genetic Background on HIV-1-Induced Vacuolar Myelopathy in Transgenic Mice"

### Table S3: Comparisons of partly inbred Tg vs non-Tg and Tg vs Tg Strains

#### A- Tg *versus* Non-Tg

| Strains Compared | Estimate | Non-adjusted p-value | Significance | Adjusted p-value | Significance |
|---|---|---|---|---|---|
| 129/J.Tg vs 129/J.NonTg | 1.96 | 1.90E-08 | *** | 0.000001 | *** |
| A/J.Tg vs A/J.NonTg | 0.89 | 0.001685 | ** | 0.062345 | ns |
| BALB/C.Tg vs BALB/C.NonTg | 0.63 | 0.023702 | * | 0.711060 | ns |
| AKR/J.Tg vs AKR/J.NonTg | 0.67 | 0.057501 | ns | 1.000000 | ns |
| C3H.Tg vs C3H.NonTg | 0.73 | 0.001873 | ** | 0.067428 | ns |
| C57BL/6.Tg vs C57BL/6.NonTg | 0.50 | 0.080747 | ns | 1.000000 | ns |
| C58/J.Tg vs C58/J.NonTg | 0.59 | 0.012922 | * | 0.400582 | ns |
| CBA/J.Tg vs CBA/J.NonTg | 0.61 | 0.027601 | * | 0.800429 | ns |
| CD-1.Tg vs CD-1.NonTg | 1.94 | 6.01E-11 | *** | 3.91E-09 | *** |
| FVB/NJ.Tg vs FVB/NJ.NonTg | 1.39 | 2.11E-05 | *** | 0.001076 | ** |
| SWR/J.Tg vs SWR/J.NonTg | 1.54 | 1.84E-07 | *** | 0.000011 | *** |

#### B- Tg *versus* Tg

| Strains Compared | Estimate | Non-adjusted p-value | Adjusted p-value (Holm) | Significance |
|---|---|---|---|---|
| A/J.Tg vs 129/J.Tg | -1.07 | 5.30E-05 | 0.002491 | ** |
| AKR/J.Tg vs 129/J.Tg | -1.29 | 2.61E-05 | 0.001279 | ** |
| AKR/J.Tg vs A/J.Tg | -0.23 | 0.348212 | 1.000000 | ns |
| BALB/C.Tg vs 129/J.Tg | -1.33 | 5.81E-07 | 0.000033 | *** |
| BALB/C.Tg vs A/J.Tg | -0.26 | 0.158328 | 1.000000 | ns |
| BALB/C.Tg vs AKR/J.Tg | -0.03 | 0.888787 | 1.000000 | ns |
| C3H.Tg vs 129/J.Tg | -1.23 | 4.77E-06 | 0.000253 | *** |
| C3H.Tg vs A/J.Tg | -0.16 | 0.394316 | 1.000000 | ns |
| C3H.Tg vs AKR/J.Tg | 0.06 | 0.792414 | 1.000000 | ns |
| C3H.Tg vs BALB/C.Tg | 0.10 | 0.602467 | 1.000000 | ns |
| C57BL/6.Tg vs 129/J.Tg | -1.21 | 8.22E-06 | 0.000427 | *** |

| | | | | |
| --- | --- | --- | --- | --- |
| C57BL/6.Tg vs A/J.Tg | -0.14 | 0.462181 | 1.000000 | ns |
| C57BL/6.Tg vs AKR/J.Tg | 0.08 | 0.735596 | 1.000000 | ns |
| C57BL/6.Tg vs BALB/C.Tg | 0.12 | 0.541805 | 1.000000 | ns |
| C57BL/6.Tg vs C3H.Tg | 0.02 | 0.922449 | 1.000000 | ns |
| C58/J.Tg vs 129/J.Tg | -1.09 | 5.74E-05 | 0.002640 | ** |
| C58/J.Tg vs A/J.Tg | -0.02 | 0.926709 | 1.000000 | ns |
| C58/J.Tg vs AKR/J.Tg | 0.21 | 0.398997 | 1.000000 | ns |
| C58/J.Tg vs BALB/C.Tg | 0.24 | 0.207216 | 1.000000 | ns |
| C58/J.Tg vs C3H.Tg | 0.14 | 0.465693 | 1.000000 | ns |
| C58/J.Tg vs C57BL/6.Tg | 0.13 | 0.535187 | 1.000000 | ns |
| CBA/J.Tg vs 129/J.Tg | -1.35 | 2.30E-06 | 0.000127 | *** |
| CBA/J.Tg vs A/J.Tg | -0.28 | 0.182681 | 1.000000 | ns |
| CBA/J.Tg vs AKR/J.Tg | -0.06 | 0.83086 | 1.000000 | ns |
| CBA/J.Tg vs BALB/C.Tg | -0.02 | 0.914944 | 1.000000 | ns |
| CBA/J.Tg vs C3H.Tg | -0.12 | 0.576211 | 1.000000 | ns |
| CBA/J.Tg vs C57BL/6.Tg | -0.14 | 0.523555 | 1.000000 | ns |
| CBA/J.Tg vs C58/J.Tg | -0.26 | 0.226321 | 1.000000 | ns |
| CD-1.Tg vs 129/J.Tg | -0.02 | 0.929086 | 1.000000 | ns |
| CD-1.Tg vs A/J.Tg | 1.05 | 3.72E-08 | 0.000002 | *** |
| CD-1.Tg vs AKR/J.Tg | 1.27 | 2.60E-07 | 0.000015 | *** |
| CD-1.Tg vs BALB/C.Tg | 1.30 | 9.78E-12 | 6.455E-10 | *** |
| CD-1.Tg vs C3H.Tg | 1.21 | 7.62E-10 | 4.877E-08 | *** |
| CD-1.Tg vs C57BL/6.Tg | 1.19 | 2.76E-09 | 1.711E-07 | *** |
| CD-1.Tg vs C58/J.Tg | 1.06 | 7.58E-08 | 0.000004 | *** |
| CD-1.Tg vs CBA/J.Tg | 1.33 | 1.27E-09 | 8.001E-08 | *** |
| FVB/NJ.Tg vs 129/J.Tg | -0.58 | 0.027914 | 0.800429 | ns |
| FVB/NJ.Tg vs A/J.Tg | 0.49 | 0.010468 | 0.345444 | ns |
| FVB/NJ.Tg vs AKR/J.Tg | 0.72 | 0.003641 | 0.123794 | ns |
| FVB/NJ.Tg vs BALB/C.Tg | 0.75 | 8.91E-05 | 0.004010 | ** |
| FVB/NJ.Tg vs C3H.Tg | 0.65 | 0.000906 | 0.036240 | * |
| FVB/NJ.Tg vs C57BL/6.Tg | 0.63 | 0.001573 | 0.059774 | ns |
| FVB/NJ.Tg vs C58/J.Tg | 0.51 | 0.01069 | 0.345444 | ns |
| FVB/NJ.Tg vs CBA/J.Tg | 0.77 | 0.000397 | 0.017071 | * |
| FVB/NJ.Tg vs CD-1.Tg | -0.55 | 0.003093 | 0.108255 | ns |
| SWR/J.Tg vs 129/J.Tg | -0.42 | 0.10599 | 1.000000 | ns |
| SWR/J.Tg vs A/J.Tg | 0.65 | 0.00085 | 0.034850 | * |
| SWR/J.Tg vs AKR/J.Tg | 0.87 | 0.00045 | 0.018900 | * |
| SWR/J.Tg vs BALB/C.Tg | 0.91 | 3.00E-06 | 0.000162 | *** |
| SWR/J.Tg vs C3H.Tg | 0.81 | 4.86E-05 | 0.002333 | ** |
| SWR/J.Tg vs C57BL/6.Tg | 0.79 | 9.86E-05 | 0.004338 | ** |

| | | | | |
|---|---|---|---|---|
| SWR/J.Tg vs C58/J.Tg | 0.66 | 0.000968 | 0.037752 | * |
| SWR/J.Tg vs CBA/J.Tg | 0.93 | 2.55E-05 | 0.001275 | ** |
| SWR/J.Tg vs CD-1.Tg | -0.40 | 0.031592 | 0.852984 | ns |
| SWR/J.Tg vs FVB/NJ.Tg | 0.15 | 0.427162 | 1.000000 | ns |

**Table S3: Comparisons of partly inbred Tg *versus* non-Tg (A) and Tg *versus* Tg (B) Strains.**

Statistical comparisons were performed using the 2-way ANOVA test with adjusted p-value by the Holm method. All pair-wise comparisons were assessed as described in legend to Fig 1.

* $p < 0.05$; ** $p < 0.01$; *** $p < 0.001$; ns, not significant.
